# Comparative Evaluation of Pharmacogenomic Bioinformatic Tools Using Genome Sequencing Data and Orthogonal Genotyping in a Real-World Patient Cohort

**DOI:** 10.64898/2026.12.09.771191

**Authors:** April Kennedy, Jeremy Zhu, Roozbeh Manshaei, Sierra Scodellaro, Raymond H. Kim, Rebekah K. Jobling, Iris Cohn

## Abstract

Pharmacogenomic bioinformatic tools have predominately been benchmarked using reference materials/data from repositories which may not reflect pharmacogenomic diversity in real-world patient cohorts. Using genome sequencing data from 197 individuals with pediatric cardiac disease, we compared outputs from Aldy, Stargazer and Cyrius with orthogonal targeted genotyping results across six pharmacogenes. Diplotype concordance ranged from 95.9-100% across *CYP2C19*, *CYP2C9, NUDT15*, *CYP3A5* and *TPMT* for Aldy and Stargazer. *CYP2D6* diplotype concordance was lower and varied considerably: Stargazer (55%), Aldy (72%) and Cyrius (81%). Phenotype concordance was equivalent to or higher than diplotype concordance across all genes. Discordance reflected detection of rare or uncharacterized alleles beyond the scope of the orthogonal comparator, low-confidence *CYP2D6* allele calls and differences in copy-number or hybrid-allele resolution. These findings support consideration of Aldy for multi-pharmacogene annotation and Cyrius as a *CYP2D6*-specific option in this cohort. A multi-tool or orthogonally supported consensus approach may help resolve complex *CYP2D6* variation.

## Introduction

Pharmacogenetic (PGx) testing provides a mechanism to optimize treatment outcomes through the identification of inherited genetic variants that affect individual responses to drug therapy (1–3). To date, clinical PGx testing has largely relied on targeted genotyping panels or gene-focused sequencing approaches (4). Although panel-based testing has propelled the implementation of PGx in both research and clinical settings, targeted assays are inherently limited to predefined variants and may not capture the full spectrum of PGx variation encountered across diverse patient populations (5–7).

Unlike targeted panel testing, exome sequencing and genome sequencing (GS) are not constrained to a pre-determined set of variants or genes, enabling the identification of rare and/or uncharacterized PGx variation that may otherwise have been missed (5–7). However, the use of GS for PGx analysis introduces technical and interpretive challenges, particularly for highly polymorphic and structurally complex pharmacogenes such as *CYP2D6* (8). More than 180 star (*) alleles of *CYP2D6* have been annotated by the Pharmacogene Variation Consortium (PharmVar) to date (9,10). Furthermore, *CYP2D6* copy number variation (CNV) and structural variation, including hybrid alleles formed with its paralog *CYP2D7*, occur at notable frequencies across global populations (11–13). It is not only imperative that secondary analysis pipelines are equipped to detect and correctly annotate PGx variants and star alleles, including complex *CYP2D6* variation, but that they can also resolve phasing ambiguity and accurately perform phenotype translation to support reliable PGx-guided therapy and dosing decisions.

Numerous bioinformatic tools have been developed to facilitate PGx variant annotation from next generation sequencing (NGS) data including Aldy (14,15), Cyrius (16), DRAGEN^TM^ (17), PharmCAT (18), PyPGx (19), Stargazer (20,21), and StellarPGx (22). These tools differ in their algorithms, programming languages, gene coverage, input requirements, variant databases, and maintenance practices. With the exception of DRAGEN^TM^, the source code for these tools is openly available through GitHub. Apart from Cyrius, which is designed specifically for *CYP2D6,* these tools can natively call variation across multiple pharmacogenes, ranging from 21 genes in PharmCAT to 88 genes in PyPGx (18,19).

Developer-lead benchmarking studies have generally reported high agreement between tool-assigned diplotype calls and validated reference materials across interrogated genes, including *CYP2D6* (14–16,18–20). In contrast, greater variability in diplotype concordance has been reported across independent benchmarking studies. These studies have also uncovered intra-tool differences in diplotype assignment between hg19/GRCh37- and hg38/GRCh38-aligned data (23,24). These findings underscore the need to validate PGx bioinformatic tools within the context of laboratory-specific pipelines. Benchmarking studies have predominantly relied on reference materials from data repositories and biobanks, including the Genetic Testing Reference Materials Coordination Program (GeT-RM) (23,24). At the time these studies were published, the GeT-RM contained 137 well-characterized samples harboring different types of variation across 28 pharmacogenes (25). A recent evaluation of 20 pharmacogenes across 70 GeT-RM samples found that 12.1% of star alleles were outdated or inconsistent, corresponding to 19.4% of diplotypes requiring revision (26). While the availability of reference materials has contributed to clinical validation efforts, the GeT-RM PGx repository is not representative of all possible rare or complex variation. As novel variants continue to be identified and catalogued, benchmarking against repository-based reference materials alone is insufficient to assess how these tools perform on diverse, real-world patient populations.

With the growing uptake of NGS for PGx analysis, it becomes increasingly important to identify bioinformatic tools that can be reliably deployed to detect and annotate rare and complex variation encountered in patient populations. In this study, we evaluated the performance of three commonly cited PGx bioinformatic tools, Aldy, Stargazer, and Cyrius, using GS data from a real-world patient population. Tool-derived diplotype and phenotype assignments were compared with orthogonal genotyping results generated using clinically validated MassARRAY® panels across six pharmacogenes.

## Subjects and Methods

### Cohort Details and Sample Collection

The analysis cohort consisted of 197 probands from families with a history of pediatric cardiovascular disease enrolled in the Ted Rogers Centre Cardiac Genome Clinic study between 2021 and 2024. This prospective study was approved by the Hospital for Sick Children Research Ethics Board (REB #1000053844 and #1000053445). Recruitment details and cohort characteristics have been previously described.(27) Ancestry composition is described in Supplementary Data 1 (Figure S1). DNA extracted from whole blood was used for PGx analyses when available. For a subset of participants (4.0%; n=8), DNA was collected from buccal swabs when banked blood-derived DNA was unavailable or was of insufficient quantity or quality.

### PGx Analyses

PGx bioinformatic tools, Aldy, Stargazer, and Cyrius, were selected for PGx variant annotation from GS data based on compatibility with hg19/GRCh37-aligned data, coverage of pharmacogenes with associated clinical PGx practice guidelines, and availability of open-source code. Concordance analyses were restricted to six pharmacogenes with available orthogonal genotyping data: *CYP2C9, CYP2C19, CYP3A5, NUDT15, TPMT* and *CYP2D6*. Aldy v4.8.3 and Stargazer v2.0.2 were used to assess variation across all six clinically actionable pharmacogenes, whereas Cyrius 1.1.1, which is specifically designed for *CYP2D6,* was additionally deployed for comprehensive structural and CNV analysis.

GS was performed on the HiSeq X system using paired-end short-read sequencing to a target mean genome-wide coverage of approximately 30x. Sequence reads were aligned to the hg19/GRCh37 reference genome using BWA. Aligned BAM files were generated through a standardized laboratory GS pipeline and processed consistently across all samples. Small-variant calling was performed using a GATK-based workflow and the resulting VCF files were used as input for Stargazer. The same hg19/GRCh37-aligned BAM files were supplied as input for Aldy, Stargazer, and Cyrius to support assessment of copy number and structural variation, including *CYP2D6* CNV and *CYP2D6*/*CYP2D7* hybrid allele detection. Samples were required to pass standard GS quality-control metrics before PGx analysis, including assessment of sequencing depth, mapping quality, sample identity, and contamination. Tools were run using default parameters.

Orthogonal genotyping was conducted using a custom VeriDose® Core MassARRAY® panel (Agena Bioscience, San Diego, CA, USA). Probes for *NUDT15* variants were added to the panel later during the study period; therefore, only a subset of participants (n=139) had results available for this gene. The panel interrogated all Tier 1 and most Tier 2 star alleles as classified by the Association of Molecular Pathology (AMP) at the time of testing (28–32). *CYP2D6* CNV and hybrid alleles were analyzed using the VeriDose^®^ CYP2D6 CNV panel on the MassARRAY® system. Haplotypes and diplotypes were analyzed using MassARRAY® Typer Analyzer version 5.0.2 and iPLEX ADME PGx Pro version 3.99.105 software. These panels were not designed to interrogate alleles of uncertain or unknown function.

### Standardization of Diplotypes and Phenotypes

To address inter-tool differences in allele nomenclature and output formatting, diplotype results were manually standardized across tools using a predefined set of rules before comparison with orthogonal genotyping results (Supplementary Methods). For example, suballeles or minor star alleles (e.g., *\*4.002*) were equated with the corresponding major star allele (e.g., *\*4*) if they had no impact on the interpretation of allele function. To minimize differences arising from tool-specific or version-specific phenotype annotations, metabolizer phenotypes from all tools were manually standardized using published CPIC diplotype-to-phenotype translation frameworks (Supplementary Methods) (33–38).

### Diplotype and Phenotype Concordance Analyses

A diplotype was considered concordant if the standardized tool-derived assignment exactly matched the MassARRAY® panel-derived diplotype. Phenotype concordance was defined as matching CPIC diplotype-translated metabolizer phenotypes between the tool and the corresponding MassARRAY® panel result. Diplotype and phenotype concordance assessments are further described in Supplementary Methods.

### Discordance Analysis

For each gene, cases of diplotype discordance that also conferred phenotype discordance were examined to determine the likely cause of the mismatch between the tool-derived call and the MassARRAY® panel result (Supplementary Methods). Discordance categories included limitations of MassARRAY® panel allele coverage, uncertain or unknown function allele assignments, uncharacterized haplotypes, and putative erroneous copy number or hybrid allele calls. Discordance categories were summarized and compared across tools.

## Results

### Bioinformatic Tool Output

A total of 197 samples were subject to concordance analyses of *CYP2C19*, *CYP2C9*, *CYP3A5*, and *TPMT*. For *NUDT15*, concordance analysis was performed on 139 samples with diplotype calls from both Aldy and Stargazer and available MassARRAY® panel results, as *NUDT15* probes were added to the panel later during the study period. Both Aldy and Stargazer produced a diplotype call for all expected samples across *CYP2C19*, *CYP2C9*, *CYP3A5*, *TPMT,* and *NUDT15*. Diplotype call rates were defined as the proportion of tool-generated calls across all expected samples and genes. Diplotype calling for *CYP2D6* was incomplete for Stargazer and Cyrius. Aldy generated a *CYP2D6* diplotype call for all 197 samples, corresponding to a call rate of 100%. Stargazer generated *CYP2D6* diplotype calls for 187 of 197 samples, corresponding to a call rate of 94.9%, while Cyrius generated *CYP2D6* diplotype calls for 190 of 197 samples, corresponding to a call rate of 96.4%. Among samples without complete *CYP2D6* calls across all three tools, nine had no Stargazer call only, six had no Cyrius call only, and one had no call from either Stargazer or Cyrius. Therefore, 181 samples had *CYP2D6* diplotype calls available from all three tools and were included in the primary *CYP2D6* concordance analyses (Figure 1). Across evaluated gene-sample outputs, additional candidate diplotypes beyond the primary or main call, were reported in 27.0% (456/1716) of Stargazer outputs and 1.4% (24/1716) of Aldy outputs. In these cases, the primary or main diplotype was used in downstream concordance analyses. Cyrius did not report alternative candidate *CYP2D6* diplotypes. Per-sample diplotype and phenotype results for all interrogated genes is available in Supplementary Data 2.

**Figure 1.**
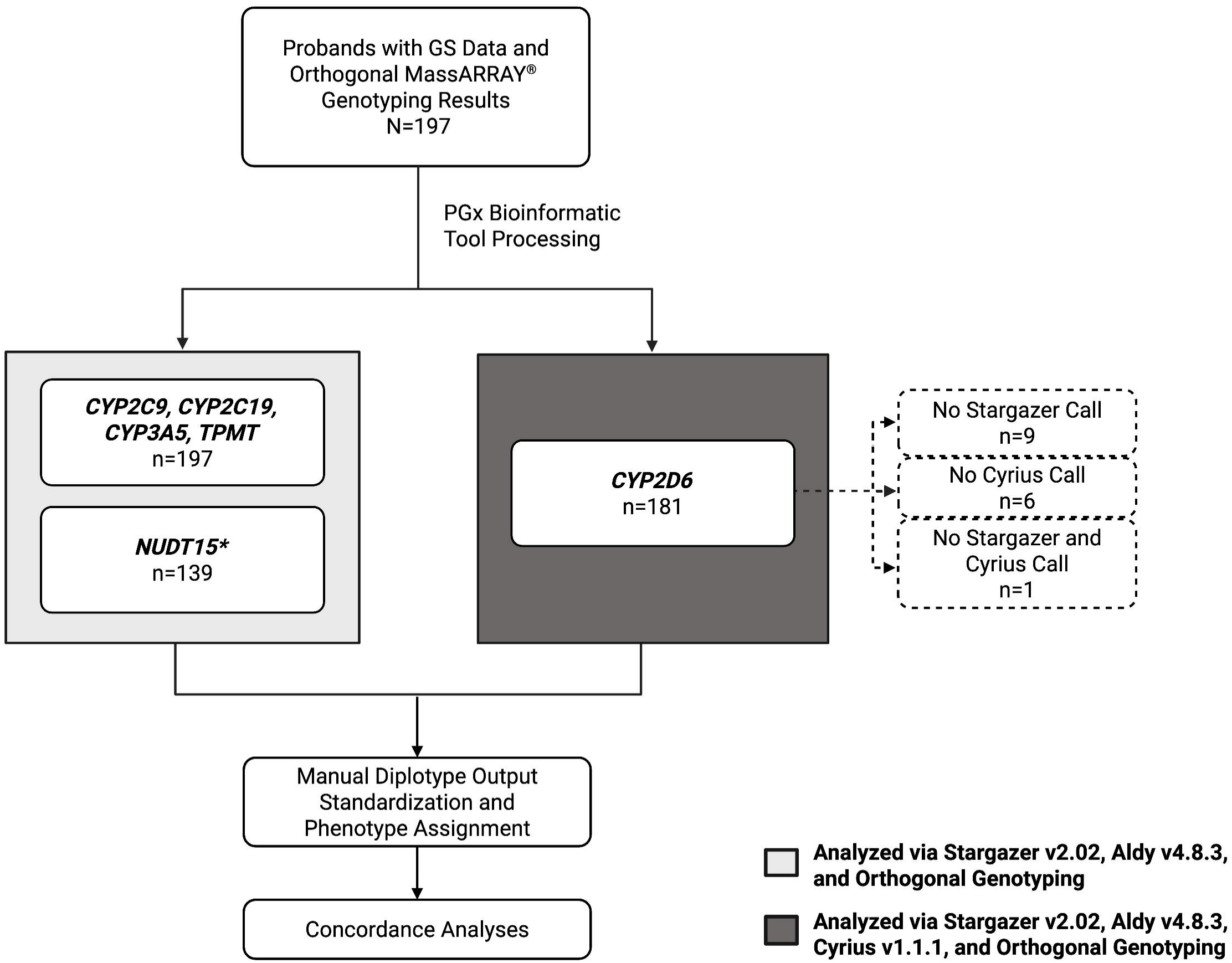
Flowchart outlining the number of samples processed by the PGx bioinformatic tools and included in downstream diplotype and phenotype concordance analyses. GS, genome sequencing PGx, pharmacogenomics

### CYP2C19, CYP2C9, CYP3A5, TPMT and NUDT15 Analyses

#### Diplotype Concordance

Manually standardized diplotype outputs from Stargazer and Aldy for *CYP2C19, CYP2C9, CYP3A5, TPMT,* and *NUDT15* were compared with corresponding results generated from the MassARRAY® panel. Across the five genes, Stargazer diplotype concordance ranged from 97.0% to 100.0%, with *CYP3A5* and *TPMT* yielding 100.0% concordance. Aldy diplotype concordance ranged from 95.9% to 100.0%, with *TPMT* yielding 100.0% concordance (Figure 2A).

**Figure 2.**
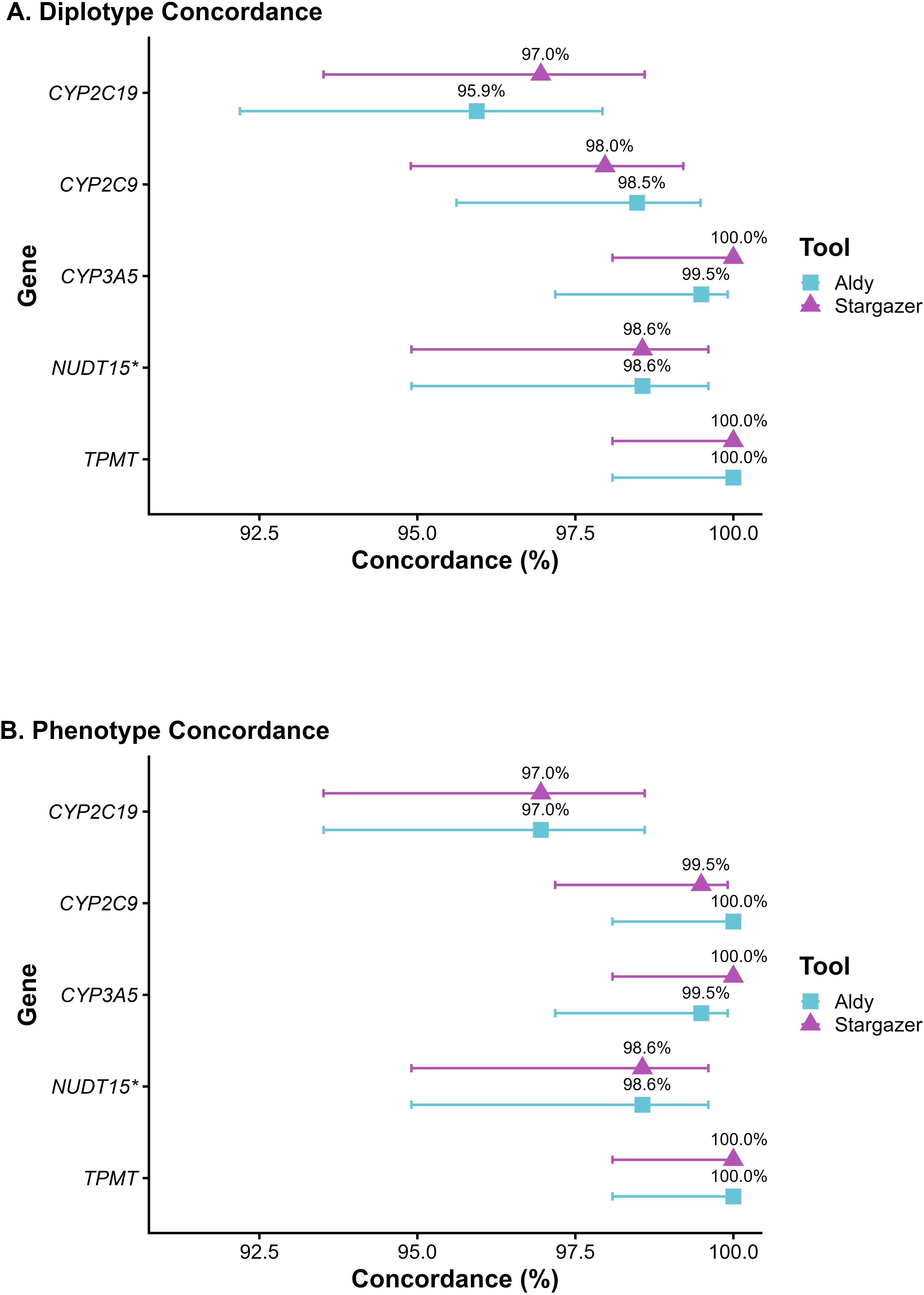
Concordance of Stargazer and Aldy with orthogonal MassARRAY® panel-derived results across *CYP2C19*, *CYP2C9*, *CYP3A5*, *NUDT15,* and *TPMT.* **(A)** Manually standardized diplotype concordance rates. (B) CPIC-translated phenotype concordance rates. Colors indicate PGx bioinformatic tool: Aldy and Stargazer. Concordance was calculated among samples with both a tool-derived call and a corresponding MassARRAY® panel result. Wilson confidence intervals were calculated and represented visually by the colored line ranges. *CYP2C19*, *CYP2C9*, *CYP3A5,* and *TPMT* analyses included 197 samples; *NUDT15* analyses included 139 samples because MassARRAY® probes for *NUDT15* were added later during the study period. The x-axis is restricted to approximately 90%-100% to improve visualization of concordance rates and confidence intervals.

#### Phenotype Concordance

CPIC-translated metabolizer phenotypes for *CYP2C19*, *CYP2C9*, *CYP3A5*, *TPMT,* and *NUDT15* from Stargazer and Aldy were compared with corresponding MassARRAY® panel-derived phenotype assignments. Across the five genes, Stargazer phenotype concordance ranged from 97.0% to 100.0%, with *CYP3A5* and *TPMT* yielding 100.0% concordance. Aldy phenotype concordance also ranged from 97.0% to 100.0%, with *CYP2C9* and *TPMT* yielding 100.0% concordance (Figure 2B).

Some discordant diplotype calls between the tools and the MassARRAY® panel were determined to be phenotypically concordant, which explains the higher phenotype concordance rates observed for *CYP2C9* and *CYP2C19* compared with diplotype concordance. For both Stargazer and Aldy, CYP2C9 phenotype concordance was 1.5% higher than diplotype concordance. For Aldy, CYP2C19 phenotype concordance was also 1.1% higher than diplotype concordance (Figure 2B). For Stargazer, three of the four discordant *CYP2C9* diplotype calls were phenotypically concordant with MassARRAY® panel-derived results. For Aldy, all three discordant *CYP2C9* diplotype calls were phenotypically concordant (Supplementary Data 2). These discordant-but-phenotypically-concordant *CYP2C9* calls were common to both tools and involved the same three samples. Specifically, in one case, both tools called *CYP2C9*6/*9*, whereas the MassARRAY® panel detected *\*1/*6*; both diplotypes translate to intermediate metabolizer phenotype with an activity score of 1.0. The MassARRAY® panel does not interrogate *CYP2C9*9* as this allele is not classified as AMP Tier 1 or Tier 2. In the other two samples, both tools called *CYP2C9*1/*9*, whereas the MassARRAY® panel detected *CYP2C9*1/*1*; both diplotypes translate to normal metabolizer phenotype with a CPIC-assigned activity score of 2.0. For Aldy, two of eight discordant *CYP2C19* diplotypes were determined to be phenotypically concordant with MassARRAY® panel-derived results. In both cases, Aldy called *CYP2C19*2/*11*, whereas the MassARRAY® panel reported *CYP2C19*1/*2*; both diplotypes translate to an intermediate metabolizer phenotype. The MassARRAY® panel does not interrogate *CYP2C19*\**11*, as this is not an AMP Tier 1 or 2 designated allele.

#### Discordance Analysis

An in-depth review was performed for cases in which diplotype discordance between a PGx tool and the MassARRAY® panel also resulted in phenotype discordance. Sources of discordance were categorized across the affected genes. Collectively, across *CYP2C19, CYP2C9, CYP3A5, TPMT,* and *NUDT15,* Stargazer and Aldy each yielded nine phenotype-discordant calls (Table 1).

**Table 1.** Summary of the sources of phenotype discordance between PGx bioinformatic tools and MassARRAY® panel-derived results for *CYP2C19*, *CYP2C9*, *CYP3A5*, and *NUDT15.* No phenotype-discordant *TPMT* calls were observed.

| **Tool** | **Gene** | **Source of Discordance** | **Counts (n)** | **Frequency (%)** |
|---|---|---|---|---|
| Aldy | *CYP2C19* | Error or limitation of genotyping panel | 1 | 11.1 |
|  | *CYP2C19* | Assignment of uncertain/unknown function allele | 3 | 33.3 |
|  | *CYP2C19* | Assignment of uncharacterized haplotype not deposited in PharmVar | 2 | 22.2 |
|  | *CYP3A5* | Assignment of uncharacterized haplotype not deposited in PharmVar | 1 | 11.1 |
|  | *NUDT15* | Error or limitation of genotyping panel | 2 | 22.2 |
| Stargazer | *CYP2C19* | Unsupported CNV<sup>a</sup> or hybrid | 2 | 22.2 |
|  | *CYP2C19* | Error or limitation of genotyping panel | 1 | 11.1 |
|  | *CYP2C19* | Assignment of uncertain/unknown function allele | 3 | 33.3 |
|  | *CYP2C9* | Unsupported CNV or hybrid | 1 | 11.1 |
|  | *NUDT15* | Error or limitation of genotyping panel | 2 | 22.2 |

<sup>a</sup>*CNV, Copy Number Variant*

Several cases of discordance stemmed from the limitations of the MassARRAY® panel, specifically its incomplete coverage of all clinically relevant and functionally characterized alleles. In one case, both Stargazer and Aldy called *CYP2C19*1/*35*, corresponding to an intermediate metabolizer phenotype, whereas the MassARRAY® panel called *CYP2C19*1/*1*, corresponding to a normal metabolizer phenotype. The panel was not equipped to interrogate *CYP2C19*35* at the time of testing, which likely explains this discordance. Additionally, the MassARRAY® panel was not designed to interrogate uncertain or unknown function alleles for clinical utility reasons. For both Stargazer and Aldy, 50.0% (3/6) of the discordant *CYP2C19* phenotypes were attributable to unknown or uncertain function allele calls, resulting in indeterminate metabolizer assignments by the tools (Table 1). Because these alleles were not interrogated by the MassARRAY® panel, the corresponding panel-derived diplotypes were reported as *CYP2C19*1/\**1 and translated to normal metabolizer phenotype.

A similar panel-coverage limitation was observed for the two discordant *NUDT15* phenotype calls in both Stargazer and Aldy output. Both tools called *NUDT15*1/*4* in one sample and *NUDT15*1/*9* in another sample, whereas the MassARRAY® panel reported *NUDT15*1/*1* for both samples (Supplementary Data 2). During the study period, *NUDT15*4* and *NUDT15*9* were classified by CPIC as uncertain function alleles and were therefore not interrogated by the MassARRAY® panel. As per the 2025 CPIC guideline update for thiopurines, these alleles are classified as no function with strong supporting evidence.(39) Under current CPIC allele function assignments, these diplotypes would translate to *NUDT15* intermediate metabolizer phenotype, which explains the observed phenotypic discordance.

For Stargazer, three phenotype-discordant calls were related to copy number assignments. Two discordant calls were attributable to unsupported copy number duplications: Stargazer called a *CYP2C19*1* duplication in one sample and a *CYP2C9*1* duplication in another sample, neither of which was corroborated by manual inspection of GS data. In a third case, Stargazer called a deletion which was not corroborated by MassARRAY® panel testing (Table 1). This deletion was confirmed in manual inspection of GS data and was attributable to limitations of the MassARRAY® panel, which at the time of testing was not equipped to detect *CYP2C19* copy number variation.

Lastly, three phenotype-discordant results were attributable to novel/uncharacterized haplotypes identified by Aldy that have not yet been deposited in PharmVar. Two cases involved novel *CYP2C19* haplotypes which resulted in indeterminate metabolizer assignments. In both cases, the MassARRAY® panel yielded different diplotype and phenotype results, reflecting differences in the variants interrogated by the panel compared with GS-based haplotype inference. One additional discordant *CYP3A5* phenotype from Aldy was also attributable to a novel haplotype assignment (Table 1).

#### *CYP2D6* Diplotype Concordance

Manually standardized *CYP2D6* diplotype outputs from Stargazer, Aldy, and Cyrius were compared with corresponding MassARRAY® panel-derived results across the 181 samples with *CYP2D6* diplotype assignments available by all three tools. Diplotype concordance was much lower for *CYP2D6* than for the other interrogated pharmacogenes, with greater inter-tool variability. Stargazer had the lowest diplotype concordance at 54.7%, followed by Aldy at 71.8%, while Cyrius yielded the highest diplotype concordance at 80.7% (Figure 3A). A pairwise assessment of tool agreement revealed that both Stargazer and Aldy had higher *CYP2D6* diplotype concordance with Cyrius than with the MassARRAY® panel results, at 71% and 87%, respectively (Supplementary Data 1; Table S1). Higher agreement between the tools reflects GS-based allele resolution which enabled the detection of uncertain function alleles not interrogated by the orthogonal genotyping panel.

**Figure 3.**
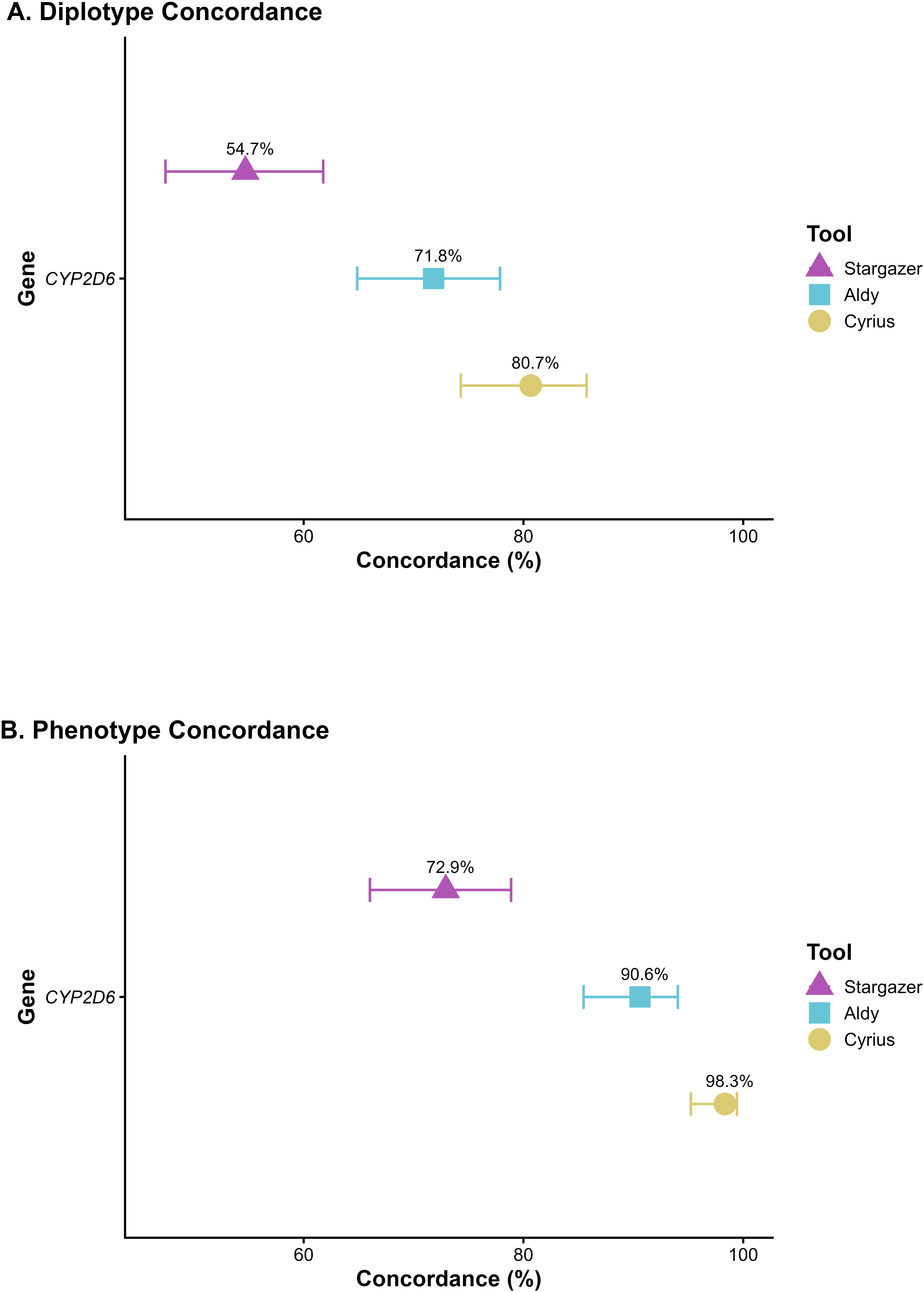
Concordance of Stargazer, Aldy, and Cyrius with orthogonal MassARRAY® panel-derived results for *CYP2D6.* **(A)** Manually standardized diplotype concordance rates. **(B)** CPIC-translated phenotype concordance rates. Colors indicate PGx bioinformatic tool: Stargazer, Aldy, and Cyrius. Concordance was calculated among 181 samples with both a tool-derived call and a corresponding MassARRAY® panel result. Wilson confidence intervals were calculated and represented visually by the colored line ranges. The x-axis is restricted to approximately 40%-100% to improve visualization of differences between tools and assessment types.

#### CYP2D6 Phenotype Concordance

CPIC-translated CYP2D6 phenotypes from Stargazer, Aldy, and Cyrius were compared with corresponding MassARRAY® panel-derived phenotype assignments. For all three tools, phenotype concordance was higher than diplotype concordance, indicating that a subset of diplotype-discordant calls translated to the same metabolizer phenotype. Phenotype concordance was 72.9% for Stargazer, 90.6% for Aldy, and 98.3% for Cyrius (Figure 3B).

For Stargazer, 40.2% (33/82) of diplotype-discordant calls were determined to be phenotypically concordant with MassARRAY® panel-derived results, which contributed to an 18.2% increase from diplotype concordance to phenotype concordance. Over half of these phenotypically concordant diplotype discrepancies (18/33; 54.5%) were attributable to differences in *CYP2D6* hybrid or CNV labelling between Stargazer and the MassARRAY® panel. The second most common source of discordant-but-phenotypically-concordant calls (14/33; 42.4%) involved *CYP2D6* alleles identified by Stargazer that were not interrogated by the MassARRAY® panel but did not alter the translated metabolizer phenotype. At the time of testing, the panel was only equipped to interrogate two normal function *CYP2D6* alleles, \**1* and \**2*. In one additional case, Stargazer identified *CYP2D6*1/*59*, corresponding to an activity score of 1.5, whereas the MassARRAY® panel reported *CYP2D6*1/*2*, corresponding to an activity score of 2.0. Although these diplotypes differed, both translated to normal metabolizer phenotype. Notably, *CYP2D6*59* shares two of three core variants with *CYP2D6*2*.

For Aldy, 66.7% (34/51) of the diplotype-discordant calls were determined to be phenotypically concordant with the MassARRAY® panel-derived results, which contributed to an 18.8% increase from diplotype concordance to phenotype concordance. A total of 22 out of 34 discordant-but-phenotypically-concordant diplotypes matched the Stargazer calls. Of the remaining 12 discordant calls, 11 were attributable to differences in hybrid or CNV labelling between Aldy and the MassARRAY® panel (Supplementary Data 2). The other discordant call involved an allele assigned by Aldy that was not interrogated by the MassARRAY® panel but did not alter phenotype assignment.

For Cyrius, most diplotype-discordant calls (32/35; 91.4%) were determined to be phenotypically concordant with the MassARRAY® panel-derived results, which contributed to a 17.6% increase from diplotype concordance to phenotype concordance (Figure 3B). Thirty of these 32 discordant-but-phenotypically-concordant diplotype calls matched the result from Stargazer and/or Aldy (Supplementary Data 2). Among the two remaining discordant calls, one involved a Cyrius call of two *CYP2D6* allele duplications in one diplotype (*\*2×2/*2×2*) that was not corroborated by the MassARRAY® panel results (*CYP2D6*2/*2×2*). Ultimately, the additional *CYP2D6*2* duplication annotated by Cyrius did not alter the assignment of CYP2D6 ultrarapid metabolizer phenotype for that sample. The other discordant-but-phenotypically-concordant diplotype call that was distinct from the diplotype assignment from Aldy (*\*3/*4+*4.021*) and Stargazer (*\*4N+*4/*13B*), was a Cyrius call of *\*3/*4×2*. For this sample, the MassARRAY® panel output was *\*3/*4*, which, like the Cyrius diplotype, would translate to a poor metabolizer phenotype.

#### CYP2D6 Discordance Analysis

For CYP2D6, phenotype discordance with the MassARRAY® panel-derived results was observed in 49 out of 181 Stargazer calls (27.1%), 17 of 181 Aldy calls (9.4%), and 3 of 181 Cyrius calls (1.7%). Sources of discordance were categorized as described above. All phenotype-discordant calls from Stargazer and Cyrius were attributable to alleles of uncertain or unknown function being called. Most phenotype-discordant calls from Aldy were also attributed to the uncertain-function allele assignments or uncharacterized haplotypes (Table 2).

**Table 2.** Summary of the sources of *CYP2D6* phenotype discordance between PGx bioinformatic tools and MassARRAY® panel-derived results.

| **Tool** | **Source of Discordance** | **Count (n)** | **Frequency (%)** |
|---|---|---|---|
| Aldy | Assignment of uncertain function allele | 9 | 52.9 |
|  | Assignment of uncertain function allele/ uncharacterized haplotype not deposited in PharmVar | 1 | 5.9 |
|  | Assignment of uncharacterized haplotype not deposited in PharmVar | 7 | 41.2 |
| Cyrius | Assignment of uncertain function allele | 3 | 100.0 |
| Stargazer | Assignment of uncertain function allele | 49 | 100.0 |

For the non-*CYP2D6* genes, the tool-assigned uncertain function alleles were confirmed by manual inspection of GS data and were most likely attributable to MassARRAY® panel allele coverage limitations. In contrast, for *CYP2D6*, several variants that define the uncertain function alleles called by the tools had low-confidence read-level support, as defined in Supplementary Methods. This was most frequent in Stargazer output, where low-confidence read-level evidence for one or more allele defining variants contributed to 26 of the 49 phenotype-discordant calls. Therefore, these CYP2D6 discordances should not be attributed solely to differences in allele coverage between GS-based tools and the MassARRAY® panel. Aldy also identified novel *CYP2D6* haplotypes as was the case for other interrogated genes, which accounted for the remaining phenotype-discordant calls because these haplotypes were not interrogated by the MassARRAY® panel (Table 2).

## Discussion

Characterization of PGx variation from NGS data necessitates bioinformatic tools that can accurately identify and annotate PGx-specific variation, including star alleles, copy number variation, hybrid alleles, and other complex structural variation in clinically important pharmacogenes such as *CYP2D6.* Tools used for clinical or translational PGx analysis should therefore be evaluated not only for their ability to detect common alleles, but also for their performance across rare and diverse variation that is reflective of global populations. In this study, we evaluated the performance of three commonly cited PGx bioinformatic tools (Stargazer, Aldy, and Cyrius) using GS data from a real-world patient cohort.

In this cohort, Aldy produced diplotype calls for all expected gene-sample combinations, including *CYP2D6*, whereas Stargazer and Cyrius had *CYP2D6* no-calls. This difference in call completeness is relevant for implementation but should be interpreted alongside diplotype and phenotype concordance. For the less structurally complex pharmacogenes evaluated in this study, including *CYP2C9, CYP2C19, CYP3A5, NUDT15*, and *TPMT*, Stargazer and Aldy performed comparatively well and showed high concordance with orthogonal MassARRAY® comparator, with some genes exhibiting 100% diplotype and phenotype concordance. In contrast, concordance was lower and more variable for *CYP2D6,* consistent with the highly polymorphic and structurally complex nature of this locus. For *CYP2D6*, Aldy demonstrated higher diplotype concordance than Stargazer (71.8% versus 54.7%). This finding is consistent with prior benchmarking studies that directly compared Aldy and Stargazer, among other multi-gene PGx annotation tools (23,40). Cyrius showed the highest *CYP2D6* diplotype concordance (80.7%) and phenotype concordance (98.3%) with orthogonal MassARRAY® panel results. This result is consistent with the tool’s *CYP2D6*-specific design and prior validation across short- and long-read sequencing datasets (16). Although many diplotype-discordant calls, particularly for *CYP2D6*, did not result in phenotype discordance, diplotype-level concordance remains important for analytical validation, reproducibility, and clinical reporting (41).

This study has several limitations. First, the MassARRAY® panel served as an orthogonal comparator but should not be interpreted as a comprehensive truth standard. Targeted PGx genotyping panels are designed to interrogate a predefined set of variants and may not detect rare alleles, uncertain or unknown function alleles, novel haplotypes, or copy number changes outside the panel design. Therefore, discordance between GS-based tools and MassARRAY® results may reflect limitations of the bioinformatics tool, limitations of the comparator assay, or both. More comprehensive orthogonal approaches, such as digital PCR or Sanger sequencing for selected variants, would strengthen future validation studies, particularly for *CYP2D6* and other structurally complex pharmacogenes. To partially address this limitation, GS reads were manually inspected for discordant cases to assess whether tool-derived calls corresponding to alleles not interrogated by the orthogonal MassARRAY® panel were supported by read-level evidence. Although some of these calls were plausibly supported by sequencing evidence, others, especially among *CYP2D6* calls from Stargazer, appeared to have limited read-level support. A prior benchmarking study found that VCF filtering based on allelic balance resolved unsupported Stargazer assignment of the uncertain function allele *CYP2D6*122*, but also introduced erroneous calls in other samples and reduced overall concordance (24). Aldy and Cyrius do not require VCF input and are therefore not affected by VCF filtering choices; however, their performance may still be influenced by read depth, mapping quality, reference alignment, and the complexity of the *CYP2D6* locus.

A second limitation is that the pharmacogenes evaluated in this analysis represent only a subset of the genes supported by Stargazer and Aldy. The six genes were selected because they had corresponding MassARRAY® panel data and associated clinical PGx-dosing guidelines. Future studies should evaluate additional clinically relevant pharmacogenes, including but not limited to *CYP2B6* and *SLCO1B1*, to assess whether the observed tool performance generalizes beyond the genes included in this study (42,43).

Prior evaluations of PGx bioinformatic tools have shown that performance may vary by reference genome build and sequencing depths (24). This study used hg19/GRCh37-aligned GS data and did not evaluate the impact of alternative reference builds, sequencing depths, or variant-calling workflows. These factors are particularly relevant for *CYP2D6*, where read mapping, paralogous sequence, copy number variation, and hybrid alleles can affect diplotype assignment. It is important to evaluate PGx bioinformatic tools within the context of laboratory-specific primary and secondary analysis pipelines. Other PGx bioinformatic tools not evaluated in this study may also demonstrate different performance. For example, PharmCAT was not assessed because of reference genome compatibility constraints and because it does not independently resolve *CYP2D6* structural variation. Newer tools, such as ursaPGx (44), also perform star allele calling, although its reliance on Cyrius algorithms for *CYP2D6* calling would need to be considered when interpreting tool comparisons. Although not evaluated herein, Aldy and Cyrius, among other tools, (14–16,19,44) support annotation of PGx variation from long-read sequencing data which could be investigated in future work.

Each tool evaluated in this study has advantages and limitations. Stargazer directly reported predicted phenotype assignments across the tested pharmacogenes; however, to minimize differences arising from tool-specific or version-specific phenotype annotations, all metabolizer phenotypes were manually standardized using the same CPIC diplotype-to-phenotype translation framework (33–38). Aldy is actively maintained and, in the version evaluated herein, incorporates more recent PharmVar haplotype definitions and CPIC functional annotations than the Stargazer and Cyrius version used in this study (15). Both Stargazer and Aldy can report multiple candidate haplotypes, typically in cases where additional phasing information would help discern the most likely diplotype. Stargazer and Aldy also have the ability to assign novel or uncharacterized haplotypes outside those deposited in PharmVar which may expand variant detection but can complicate clinical interpretation when allele function is unknown. Cyrius has narrower gene coverage because it is designed specifically for *CYP2D6*, but this focused design may be advantageous for resolving copy number variation and hybrid structures.

Overall, these findings suggest that Aldy is an appropriate tool when broad pharmacogene coverage and active database maintenance are priorities, whereas Cyrius appears to be a strong *CYP2D6*-specific option based on its higher concordance with orthogonal testing in this cohort. However, tool selection should depend on the intended clinical or research use case, required pharmacogene coverage, compatibility with the local sequencing pipeline, database maintenance, interpretability of output, and ability to support clinically relevant phenotype translation.

Ultimately, PGx bioinformatic tools should undergo rigorous internal analytical validation before implementation in clinical or translational workflows. Validation should include assessment of diplotype and phenotype concordance, no-call rates, reproducibility, performance across complex loci such as *CYP2D6*, and evaluation of discordant calls using appropriate orthogonal methods. Given the complexity of *CYP2D6*, a multi-tool or orthogonally supported consensus approach may be valuable for resolving complex or uncertain calls, particularly in cases involving CNVs, hybrid alleles, or rare haplotypes. As PGx analysis increasingly shifts from targeted genotyping to NGS-based approaches, robust tool validation and transparent interpretation of discordant findings will be essential to support reliable PGx-guided therapy.

## Author Contributions

AK, IC, RKJ, and RHK designed the research. RM performed secondary and tertiary analyses of genome sequencing data, including deploying and troubleshooting the bioinformatic tools investigated herein. AK and JZ reviewed bioinformatic tool output, performed diplotype and phenotype concordance analyses, and generated figures. AK standardized tool output and conducted statistical analyses. AK, JZ, and SS reviewed the data. AK, JZ, RM drafted the manuscript and IC, SS, RKJ, and RHK revised the manuscript. All authors approved the version to be published.

## Acknowledgments

We would like to thank Marci Schwartz, Olivia Moran, Xin Chen, and Veronika Katsiuk for their ongoing contributions to this study.

## Data Availability

The datasets generated during and/or analyzed during the current study are available from the corresponding author on reasonable request.

## Supplementary Materials

Supplementary Methods

Supplementary Data 1

Supplementary Data 2

