## Supplementary Methods for "Comparative Evaluation of Pharmacogenomic Bioinformatic Tools Using Genome Sequencing Data and Orthogonal Genotyping in a Real-World Patient Cohort"

**Manual Standardization of Diplotype Output**

**Table 1.** Rules applied to standardize PGx haplotype and diplotype output from bioinformatic tools prior to concordance analysis.

| **Category** | **Standardization Rule** | **Example Input** | | **Standardized Output** |
| --- | --- | --- | --- | --- |
| **General** | Minor or suballele designations were collapsed to the corresponding parent star allele when the distinction did not alter allele function or phenotype interpretation. | **4.002; *3A* | | **4*; **3* |
|  | Stargazer haplotype output was converted to standardized diplotype format using “/” to separate alleles | **1* | **2* | **1/*2* |
|  | Allele order was not considered when comparing diplotype calls between tools and MassARRAY® results. | **4+*68/*1* | | Equivalent to **1/*4+*68*,  **1/*68+*4*,  **68+*4/*1* |
| **Gene-Specific** | *CYP2C19*38* was treated as *CYP2C19*1* because **1.001* was revised to **38* in PharmVar allele standardization updates. | **38* | | **1* |
|  | *NUDT15*2* was treated as *NUDT15*3* because **2* has been merged with **3* in PharmVar allele standardization updates. | **2* | | **3* |
|  | *CYP3A5*2* was treated as *CYP3A5*3* because **2* has been retired and is now catalogued as **3.001* in PharmVar allele standardization updates. | **2* | | **3* |

**Manual Standardization of Phenotype Assignment**

A review of metabolizer phenotype translation frameworks implemented by each bioinformatic tool was undertaken. Aldy v4.8.3 assigns haplotypes using PharmVar v6.2.14 annotations for *CYP2C9, CYP2C19, CYP2D6, CYP3A5* and *NUDT15*, and PharmGKB (June 2020) and Pharmacoscan R9 for *TPMT*. Aldy also assigns phenotypes using CPIC definitions. Cyrius v1.1.1 uses *CYP2D6* allele definitions based on an earlier PharmVar (dated July 15, 2020) for *CYP2D6* diplotype assignment and does not assign metabolizer phenotypes. Stargazer v2.0.2 assigns haplotypes, diplotypes, and predicted phenotypes using a static internal translation database based upon PharmVar. In considering possibility variability from tool-specific or version-specific phenotype annotations, diplotypes were manually translated to metabolizer phenotypes using published CPIC-developed diplotype-to-phenotype translation frameworks for each of the interrogated genes (33-38). If a tool assigned a novel or uncharacterized haplotype that had not been deposited in PharmVar, the corresponding metabolizer phenotype was classified as indeterminate.

**Diplotype Concordance Analysis**

Manually standardized tool-generated diplotype output was then compared with orthogonal results generated by the MassARRAY® panel. In cases where a tool generated more than one candidate diplotype, the diplotype identified by the tool as the primary or main call was selected for concordance analysis. For each gene and tool, concordance denominators were defined as the number of samples with both a tool-derived diplotype call and a corresponding MassARRAY® result. A diplotype was considered concordant if the standardized tool-derived assignment exactly matched the MassARRAY® panel-derived diplotype.

**Phenotype Concordance Analysis**

Phenotype concordance was defined as matching CPIC-translated metabolizer phenotypes between the tool-derived diplotype and the corresponding MassARRAY® panel result. Diplotype discordance did not necessarily result in phenotype discordance; for example, *CYP2D6*1/*1 and CYP2D6*1/*2* represent distinct diplotypes but both translate to normal metabolizer status.

**Discordance Analysis**

Manual review of discordant calls was performed using hg19/GRCh37-aligned BAM files and, where applicable, matched VCF files generated from the same GS pipeline used for PGx tool input. For SNV- and indel-defined star alleles, read-level support was assessed by reviewing variant depth, total local read depth, allelic balance, mapping quality, and consistency with the corresponding VCF genotype. Low-confidence read support was defined as allelic imbalance, with the variant present in <25% of reads, and/or low mapping quality, defined as MAPQ <20. For putative *CYP2D6* copy number or hybrid calls, read depth patterns across *CYP2D6* and *CYP2D7*-informative regions were reviewed where possible and compared with the corresponding MassARRAY® *CYP2D6* CNV panel result.
