## Supplementary Data 1 for "Comparative Evaluation of Pharmacogenomic Bioinformatic Tools Using Genome Sequencing Data and Orthogonal Genotyping in a Real-World Patient Cohort"

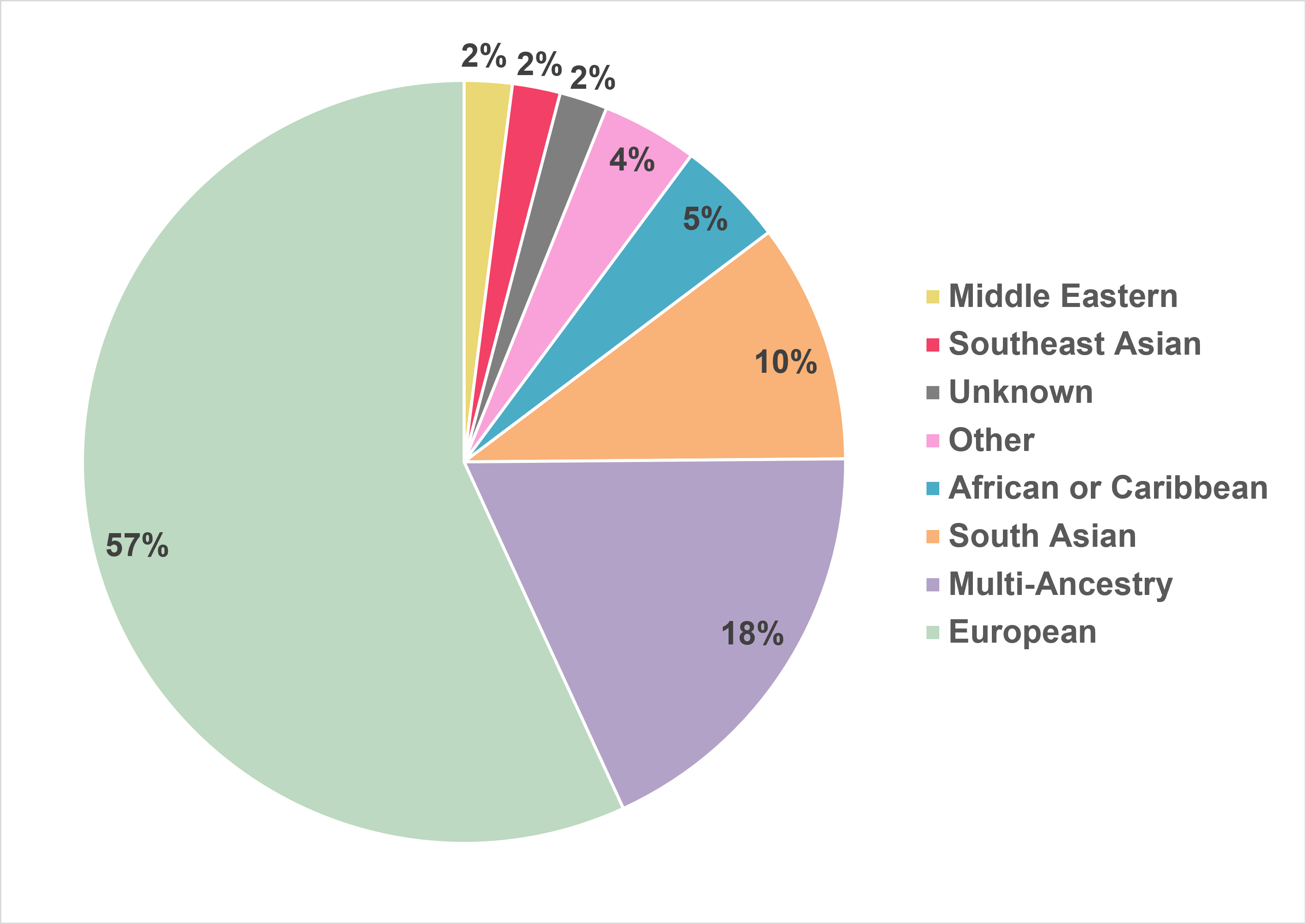

**Figure S1.** A**ncestry composition of the analysis cohort (N=197).** Self-reported maternal and paternal ethnicities/ancestries were transformed into broad geographic ancestry categories by investigators. Participant-level ancestry categories were assigned using reported maternal and paternal ancestry information. “Multi-Ancestry” was assigned when multiple distinct geographic paternal and maternal ethnicities/ancestries were reported. “Unknown” ancestry was assigned when paternal and/or maternal ethnicity/ancestry data was unavailable. The “Other” category consisted of any investigator-assigned geographic ancestries that comprised <2% of all ancestries which included Southeast and East Asian (n=2), Hispanic North or Central American (n=2), Middle Eastern and African (n=1), Middle Eastern and West Asian (n=1), Indigenous (n=1), and South American (n=1).

**Table S1.** Pairwise inter-tool and tool versus orthogonal MassARRAY® comparator diplotype concordance across *CYP2C19, CYP2C9, CYP2D6, CYP3A5, NUDT15,* and *TPMT.* Concordance estimates are shown with 95% Wilson confidence intervals.

| **Gene** | **Comparison** | **Diplotype Concordance, %** | **Samples (n)** | **95% CI** |
| --- | --- | --- | --- | --- |
| *CYP2C19* | Stargazer vs. Aldy | 96.4 | 197 | 92.8-98.3 |
| *CYP2C19* | Stargazer vs. MassARRAY® | 97.0 | 197 | 93.5-98.6 |
| *CYP2C19* | Aldy vs. MassARRAY® | 95.9 | 197 | 92.2-97.9 |
| *CYP2C9* | Stargazer vs. Aldy | 99.5 | 197 | 97.2-99.9 |
| *CYP2C9* | Stargazer vs. MassARRAY® | 98.0 | 197 | 94.9-99.2 |
| *CYP2C9* | Aldy vs. MassARRAY® | 98.5 | 197 | 95.6-99.5 |
| *CYP2D6* | Stargazer vs. Aldy | 64.6 | 181 | 57.4-71.2 |
| *CYP2D6* | Stargazer vs. Cyrius | 71.3 | 181 | 64.3-77.4 |
| *CYP2D6* | Stargazer vs. MassARRAY® | 54.7 | 181 | 47.4-61.8 |
| *CYP2D6* | Aldy vs. Cyrius | 86.7 | 181 | 81.0-90.9 |
| *CYP2D6* | Aldy vs. MassARRAY® | 71.8 | 181 | 64.9-77.9 |
| *CYP2D6* | Cyrius vs. MassARRAY® | 80.7 | 181 | 74.3-85.8 |
| *CYP3A5* | Stargazer vs. Aldy | 99.5 | 197 | 97.2-99.9 |
| *CYP3A5* | Stargazer vs. MassARRAY® | 100.0 | 197 | 98.1-100.0 |
| *CYP3A5* | Aldy vs. MassARRAY® | 99.5 | 197 | 97.2-99.9 |
| *NUDT15* | Stargazer vs. Aldy | 100.0 | 139 | 97.3-100.0 |
| *NUDT15* | Stargazer vs. MassARRAY® | 98.6 | 139 | 94.9-99.6 |
| *NUDT15* | Aldy vs. MassARRAY® | 98.6 | 139 | 94.9-99.6 |
| *TPMT* | Stargazer vs. Aldy | 100.0 | 197 | 98.1-100.0 |
| *TPMT* | Stargazer vs. MassARRAY® | 100.0 | 197 | 98.1-100.0 |
| *TPMT* | Aldy vs. MassARRAY® | 100.0 | 197 | 98.1-100.0 |
